# A photoactivatable IGFR in *Caenorhabditis elegans*

**DOI:** 10.64898/2026.12.22.775896

**Authors:** James Mullin, Elijah Gordon, Camille Torrico, Andrew Gordus

## Abstract

Insulin-like growth factor (IGF) signaling links growth, reproduction, and aging to nutritional status. However, the timing and location of IGF signaling strongly influence phenotypic outcomes. Currently, available transgenic tools limit precise, simultaneous control of IGF signaling over space and time, making it difficult to understand the temporal characterization of IGF signaling dynamics and its influence on animal health.

To address this, we adapted a light-inducible photoreceptor strategy to *Caenorhabditis elegans*, which encodes a single IGF receptor, DAF-2. We developed a strain expressing an optogenetically-controlled DAF-2 (Opto-DAF-2) using previously studied LOV-domain proteins that facilitate blue-light-dependent homodimerization. We report that blue-light stimulation of Opto-DAF-2 is sufficient to impact orthogonal readouts of DAF-2 signaling in vivo. Although this first-generation construct has current limitations, it provides a foundation for enhanced spatiotemporal control of IGF signaling and its impact on the health of multicellular organisms.

## Introduction

Insulin and insulin-like growth factor (IGF) signaling play critical roles in numerous invertebrates and vertebrates alike. Increased binding of IGFs with the IGF-1 receptor has been observed in human melanomas and carcinomas (Brahmkhatri et al. 2015), whereas in mice, IGF-1 reduction due to dietary restriction can lead to cancer resistance and enhanced lifespan (Weindruch et al. 1986; Dunn et al. 1997). Similarly, in *Caenorhabditis elegans*, impaired IGF signaling can effectively double an animal’s lifespan, though if reduced IGF signaling occurs too early in development, it can result in growth retardation, germline shrinkage, and reduced brood size. These studies suggest that regulation of fluctuations in IGF signaling is critical to controlling aging- and disease-related phenotypes (Venz et al. 2021), but currently available transgenic tools limit precise and simultaneous control of the spatial and temporal aspects of IGF signaling.

Optogenetics has been a useful tool in neurobiology, where expression of channelrhodopsin from green algae in the neurons of different organisms facilitated precise, light-responsive control of neuronal activity (Zemelman et al. 2002; Fenno et al. 2011). Looking to extend light-gated stimulation to the receptor tyrosine kinase (RTK) subfamily, Grusch and colleagues identified protein domains that underwent homodimerization in response to blue light. They chose blue-light sensing protein domains belonging to the light-oxygen-voltage-sensing (LOV) domain and linked them to the intracellular catalytic domains of FGFR1, EGFR, and RET; all of these human RTKs lacked their extracellular ligand-binding domains. Their findings suggested that the LOV domain of aureochrome1 from *V. frigida*, when chimerically attached to these independent kinase domains, was able to successfully dimerize and induce receptor trans-phosphorylation and signal propagation in response to blue light stimulation when expressed in cell culture. Additionally, they were able to regulate their respective downstream signaling pathways in these cells with both a high spatial and temporal resolution on the order of minutes (Grusch et al. 2014). This suggested that the power of optogenetics could be harnessed to manipulate RTKs in vivo.

Previous cell culture work suggests that cells can respond within minutes to IGFR activation (Hu et al. 2008). In order to enhance the temporal resolution with which IGF signaling could be controlled in multicellular organisms, we turned to DAF-2, the sole IGF receptor in *C. elegans*, which regulates reproductive development, stress resistance, and longevity through signaling cascades with numerous transcription factors (Gami and Wolkow 2006). We generated an optogenetically-inducible DAF-2 (Opto-DAF-2) with the hope of stimulating ligand-independent IGF signaling in worms. We introduced this construct to *daf-2 (e1370)* mutants, that possess a temperature-sensitive allele that drastically reduces endogenous DAF-2 signaling in all cells of mutant nematodes incubated at 25°C (Kimura et al. 1997). Using this model, we demonstrated that transgenic expression and stimulation of Opto-DAF-2 is sufficient to impact subcellular localization of transcription factors associated with DAF-2, downstream transcription and translation, and phenotypes associated with survivability.

## Materials and Methods

### Animal Maintenance and Image Preparation

Nematodes were grown and maintained under modified standard conditions using 6 cm nematode growth medium (NGM) plates and fed *Escherichia coli* HB101(Brenner 1974; Stiernagle 2006). For DAF-16::mScarlet imaging, worms were picked at the young L4 stage before being incubated in their respective temperatures (15°C or 25°C) and lighting conditions. For PHSP-16.2::mCherry imaging, worms were picked at L4 stage before incubation in their respective temperature (15°C, or 35°C followed by 20°C recovery) and lighting conditions. Fluorescence was used on a dissecting microscope to verify expression of transgenic intestinal Opto-DAF-2::GFP, but time exposed to fluorescent light was minimized.

#### Optogenetics

LED illumination rigs were used as described previously (Parker et al. 2024). If a group of worms was to be exposed to blue light (BL), their 6 cm plate was placed in a clear 10 cm petri dish upside down, which was then placed on top of one of the arenas of the optogenetic rig. If worms were not to be exposed to blue light (No BL), they were placed in a fully blacked-out 10 cm petri dish upside down, which was then placed on top of one of the arenas of the optogenetic rig. This controlled for any additional heat from the optics which might influence the results.

### Worm Strains

AGG0185, AGG0167, and AGG0193 were generated by injecting their respective constructs into *daf-2 (e1370)* mutants using standard microinjection protocol (Mello et al. 1991). Expression of Opto-DAF-2::GFP was verified via fluorescent microscopy using a dissecting microscope.

**Table 1.**
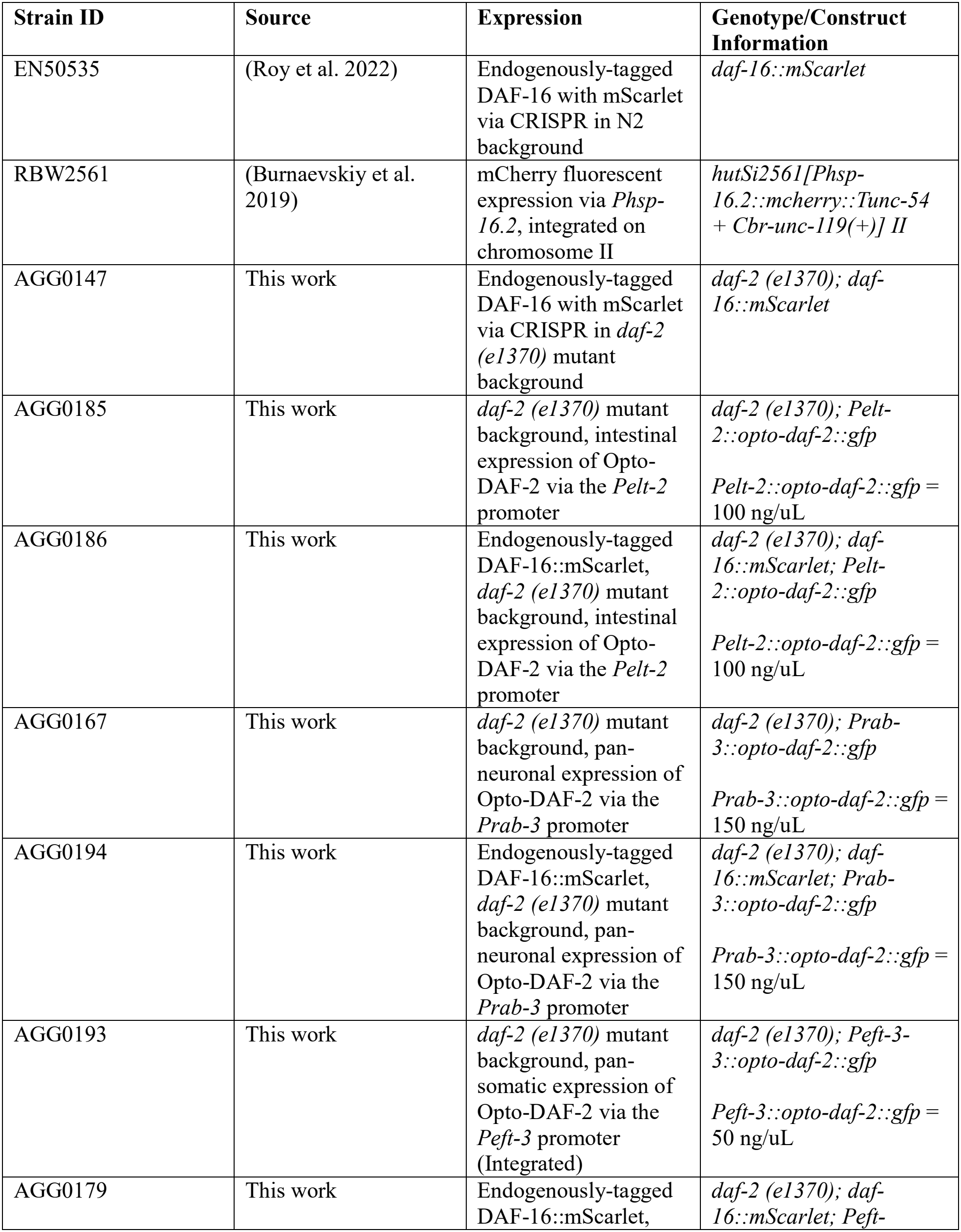
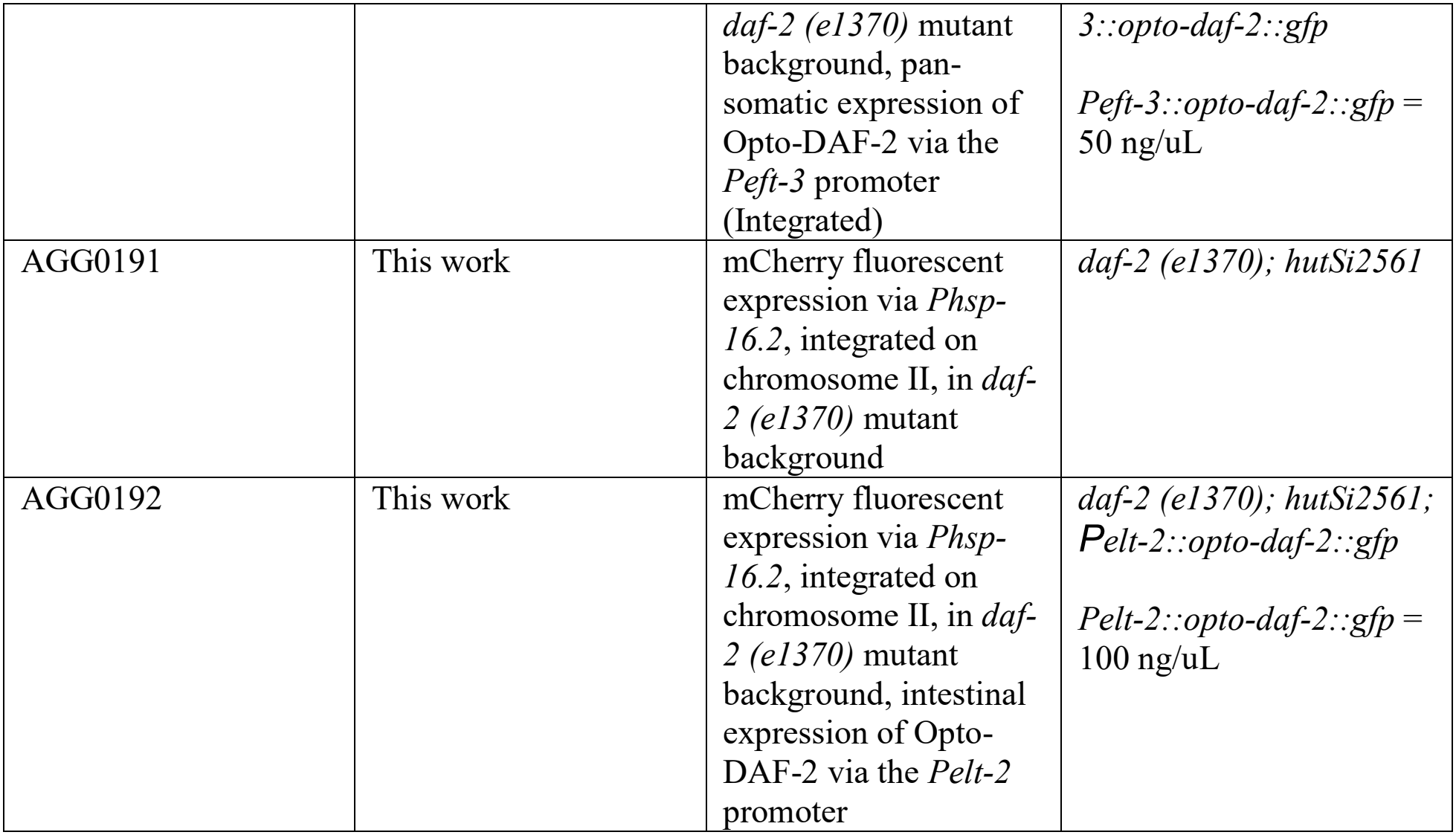
Strains.

EN50535 was generously donated from Dr. Florence Solari’s lab. It was then crossed into the *daf-2 (e1370)* mutant background.

RBW2561 was generously donated from Dr. Alexander Mendenhall’s lab. It was then crossed into the *daf-2 (e1370)* mutant background and also to AGG0185. Expression of Opto-DAF-2::GFP was verified via fluorescent microscopy.

### Optogenetic Arena

The optogenetic arenas used in this work were created by Dr. Abel Corver and Dr. Ariel Parker (Parker et al. 2024). In this setup, a Teensy 3.2 control board controlled up to 6 different sets of LED lights, which were positioned in the bottom of each arena. Pulse width modulation (PWM) timing of the LEDs was defined by the Teensy. An LED current driver on the LED boards modulated the LED intensities based on the PWM input from the Teensy. A capacitor was in parallel to the LEDs to dampen noise from voltage fluctuations (Figure 1). Typical illumination was pulsing of 5 seconds on, 5 seconds off, with light intensities ranging from 0.01-40 µW/mm^2^.

**Figure 1:**
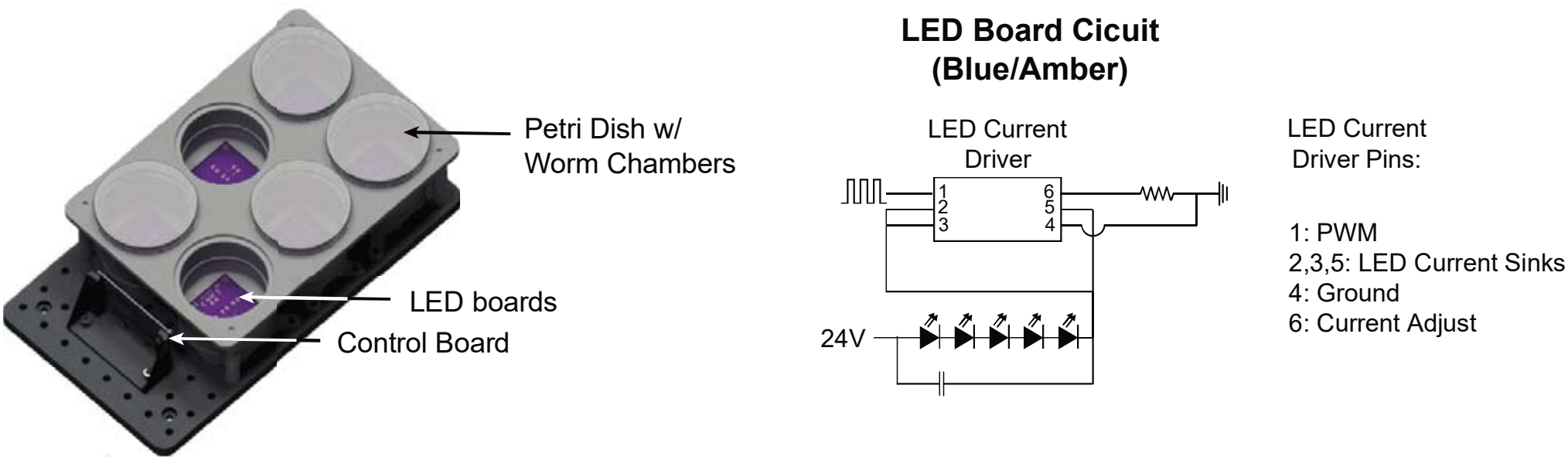
Optogenetics arena used for blue light stimulation. Image and diagram borrowed from (Parker et al. 2024).

### Compound Microscopy

Microscopy was performed using a Nikon Eclipse Ti2 inverted microscope. Images were taken using a 40x water objective (Nikon N Apo LWD 40x / 1.15 WI IS). Live worms were mounted onto 1.5% agarose pads that contained a drop of 10 mM tetramisole hydrochloride (Sigma-Aldrich) dissolved in S-basal buffer. Worms were imaged in batches of 10-15 worms at a time, with any individual session lasting no longer than 20 minutes. Each worm had a Z-stack image taken of its intestinal cells, with separate images taken for each stack at 470 nm and 575 nm for GFP fluorescence and mScarlet/mCherry expression, respectively.

### Quantification of Subcellular Localization of DAF-16::mScarlet

We quantified DAF-16::mScarlet fluorescent intensity with ImageJ. Each Z-stacked image was separated into stacks for red- and green-field images. A maximum-intensity projection was generated for each field. ROIs were then generated for the 12-16 intestinal cell nuclei immediately following the anterior-most cells comprising Ring I (Mendenhall et al. 2015) based on positioning of the worm. Lastly, a region of cytoplasm close to one of the intestinal nuclei that was devoid of any gut autofluorescence was selected as the cytoplasmic ROI. To establish a ratio value to quantify subcellular localization of DAF-16::mScarlet, we used the following equation:

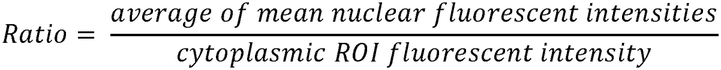

### Colocalization Analysis of Opto-DAF-2::GFP and DAF-16::mScarlet Fluorescence

Using the same ROIs generated in the previous method, we measured the mean fluorescent intensity of intestinal nuclei from the maximum-intensity projections of both green- and red-field images. The results were then plotted in a scatterplot to assess for correlation.

### Acute Heat Stress Assay

An acute thermotolerance assay was adapted and modified from Veuthey and colleagues (Veuthey et al. 2024). For each strain and group, two plates containing 10-15 worms were first placed onto optogenetic rigs (pulsing 5 seconds on, 5 seconds off, 2.6 µW/mm^2^ intensity blue light) for 30 minutes at 20°C. One plate was in a clear petri dish (BL condition), and the other plate was in a blacked-out petri dish (No BL condition). Following this incubation period, the plates were then moved to optogenetic rigs (same pulsing, same BL intensity) in a 35°C incubator for 15 minutes in their respective clear or blacked-out petri dishes. Following this incubation, the worms were moved back into their optogenetic rigs at 20°C for 70 minutes of recovery with or without BL. Following this recovery period, worms were imaged via compound microscopy to assess for GFP and mCherry fluorescence. This process was repeated for each group once per experimental day.

### Quantification of PHSP-16.2::mCherry Fluorescence

We quantified PHSP-16.2::mCherry fluorescent intensity with ImageJ. Each Z-stacked image was separated into separate stacks for red- and green-field images. A maximum-intensity projection was then generated for each field. Four separate ROIs were generated for each worm: the first ROI encompassed intestinal cells of Ring I and II, the second encompassed Rings III, IV, and V, the third contained Rings VI and VII, and the fourth had Rings VIII and IX (Mendenhall et al. 2015). A fifth ROI was also generated for background subtraction. The mean fluorescent intensities of each ROI were averaged together, generating one overall mean fluorescent value per worm.

### Prolonged Heat Stress Assay

The prolonged thermotolerance assay was adapted and modified from De Rosa and colleagues (José De Rosa et al. 2019; Veuthey et al. 2024). For each condition, one 6-cm plate containing 20-30 animals was used per trial. Worms were selected as L4s and incubated at 20°C for 14 hours. Plates were sealed with parafilm and placed into clear (BL) or blacked-out (No BL) petri dishes. During the 14-hour incubation, neither BL nor No BL conditions received any blue light stimulation. Plates were then placed into optogenetic rigs (pulsing 5 seconds on, 5 seconds off, 2.6 µW/mm^2^ intensity blue light) in a 35°C incubator for 5 hours. Following this incubation, worms were moved back into 20°C incubation with no blue light exposure to recover for 20 hours. Following recovery, animals were scored as dead if they failed to respond to prodding with a platinum-wire pick to the nose.

## Results

### Opto-DAF-2 is capable of cell-type-specific expression in *C. elegans*

As previously proposed, a plasmid for Opto-DAF-2 was generated containing the cDNA of the kinase domain of *daf-2*, a myristoylation sequence (or this sequence along with the transmembrane domain sequence from *daf-2*), the sequence of VfAU1, and a GFP fluorescent reporter (Figure 2A). Multiple variants of this plasmid were generated, each containing one of three separate promoters: *Peft-3* for somatic expression, *Prab-3* for pan-neuronal expression, and *Pelt-2* for intestinal expression. Upon successful cloning and injections of these plasmids, GFP expression was confirmed in somatic cells, neuronal cells, and intestinal cells, respectively (Figure 2B-D).

**Figure 2:**
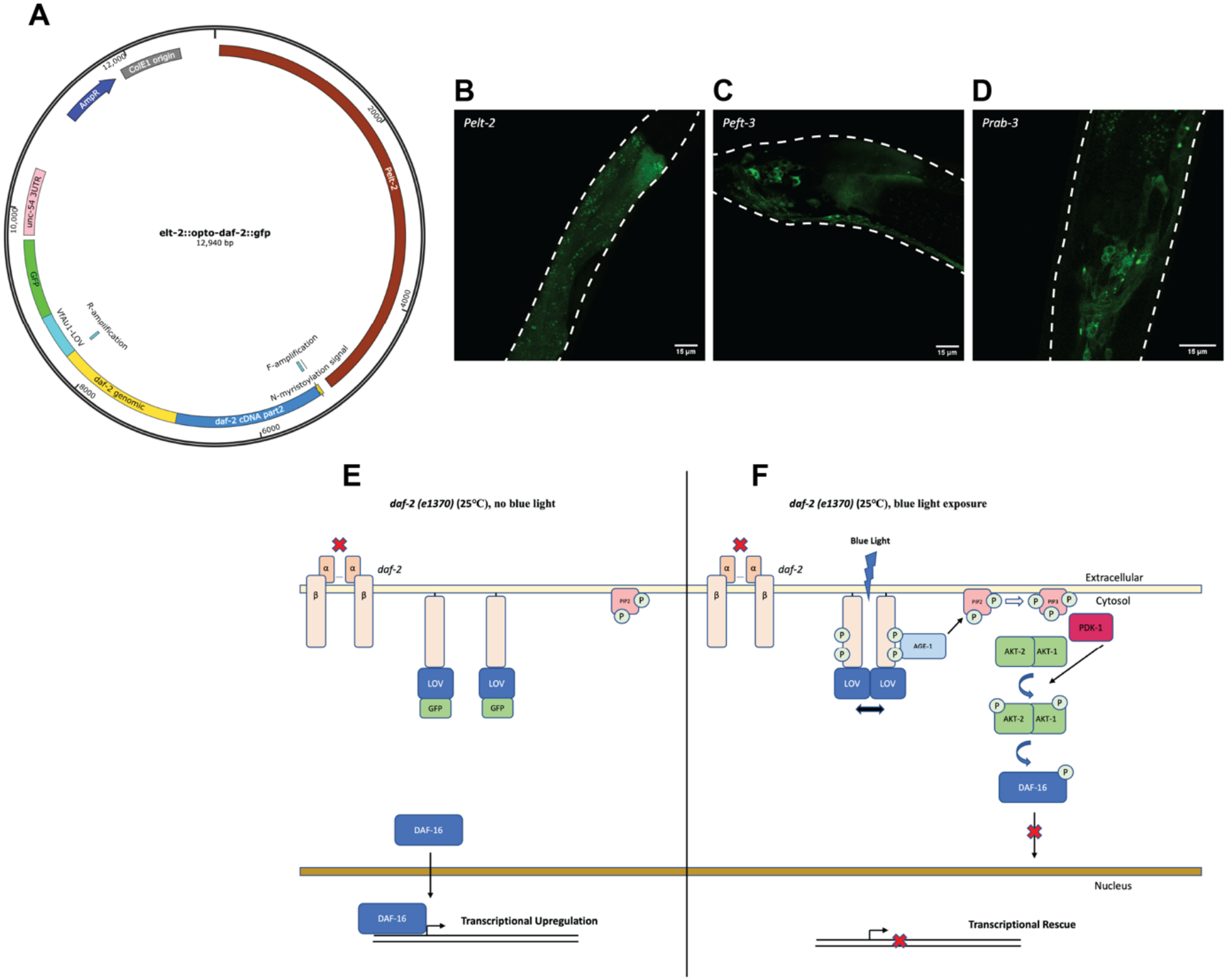
Sequence, GFP expression, and proposed mechanism of action of Opto-DAF-2. [A] The Opto-DAF-2 construct contains the same LOV domain utilized by Grusch and colleagues for their Opto-RTKs (VfAU1), the kinase domain of the DAF-2 cDNA utilized by Zhen and colleagues, a myristoylation domain to allow for plasma membrane attachment (N-Myr), a GFP reporter, and a variable promoter (*Pelt-2* is showcased). [B-D] Confocal images of [B] intestinal-, [C] somatic-, and [D] pan-neuronal-driven GFP expression of Opto-DAF-2. [E] In *daf-2 (e1370)* mutants, at the nonpermissive temperature of 25°C in the absence of blue light, a downregulation of DAF-2 signaling is expected, resulting in increased nuclear localization and transcriptional regulatory activity of DAF-16. [F] Under the same conditions, but in the presence of blue light, we hypothesize that Opto-DAF-2 will activate and phosphorylate DAF-16, resulting in its sequestration to the cytoplasm.

### Quantification of DAF-16::mScarlet demonstrates increased nuclear localization of DAF-16 in *daf-2 (e1370)* mutants at 25°C

In order to determine if endogenous fluorescently-tagged DAF-16 could be quantitatively analyzed as a readout of subcellular localization, we crossed animals endogenously expressing *daf-16::mScarlet* (Roy et al. 2022), with *daf-c* mutant *daf-2 (e1370)* nematodes, a temperature-sensitive, loss of function mutation, which results in an amino acid change of proline to serine in the kinase domain of the receptor (Kimura et al. 1997; Roy et al. 2022). When incubated at the nonpermissive temperature of 25°C, these worms experience a knockdown of DAF-2 signaling, resulting in dauer formation in developing larvae. Since reduction of DAF-2 signaling in these mutants leads to nuclear localization of DAF-16, we expected to see an increase of nuclear localization of DAF-16::mScarlet in worms incubated at 25°C compared to those incubated at 15°C.

We expected that DAF-16 would reach peak nuclear localization in worms following around 2 hours of incubation at 25°C (Demirbas et al. 2023). Since the signal of endogenously tagged DAF-16::mScarlet was much dimmer than transgenic expression of DAF-16::GFP, we opted to quantify the fluorescence of mScarlet in the intestinal cells of the worms. As worms age, an increase of autofluorescence is observed in the gut. This is hypothesized to result from the accumulation of a gut granule called lipofuscin, a molecular waste product that accumulates within lysosomes in aging cells (Coburn and Gems 2013). To best mitigate the accumulation of these granules in the stressed worms we imaged, we opted to examine worms in the early L4 larval stage. Following incubation at 15°C or 2-hour incubation at 25°C, we derived a ratio value similar to the one utilized by Demirbas and colleagues to determine relative values for subcellular localization in stressed and non-stressed worms (see materials and methods). We hypothesized that, in the absence or reduction of DAF-2 signaling, DAF-16::mScarlet would increase nuclear localization and therefore increase this derived ratio value relative to control. Our results suggested that there was a significant increase in the ratio value of worms incubated at 25°C for 2 hours compared to those incubated at 15°C (Figure 3), suggesting that the downregulation of DAF-2 signaling resulted in increased nuclear localization of DAF-16::mScarlet. Additionally, prolonged incubation at 25°C did not further increase this ratio value, suggesting that DAF-16::mScarlet achieved peak nuclear accumulation following 2 hours of incubation at 25°C.

**Figure 3:**
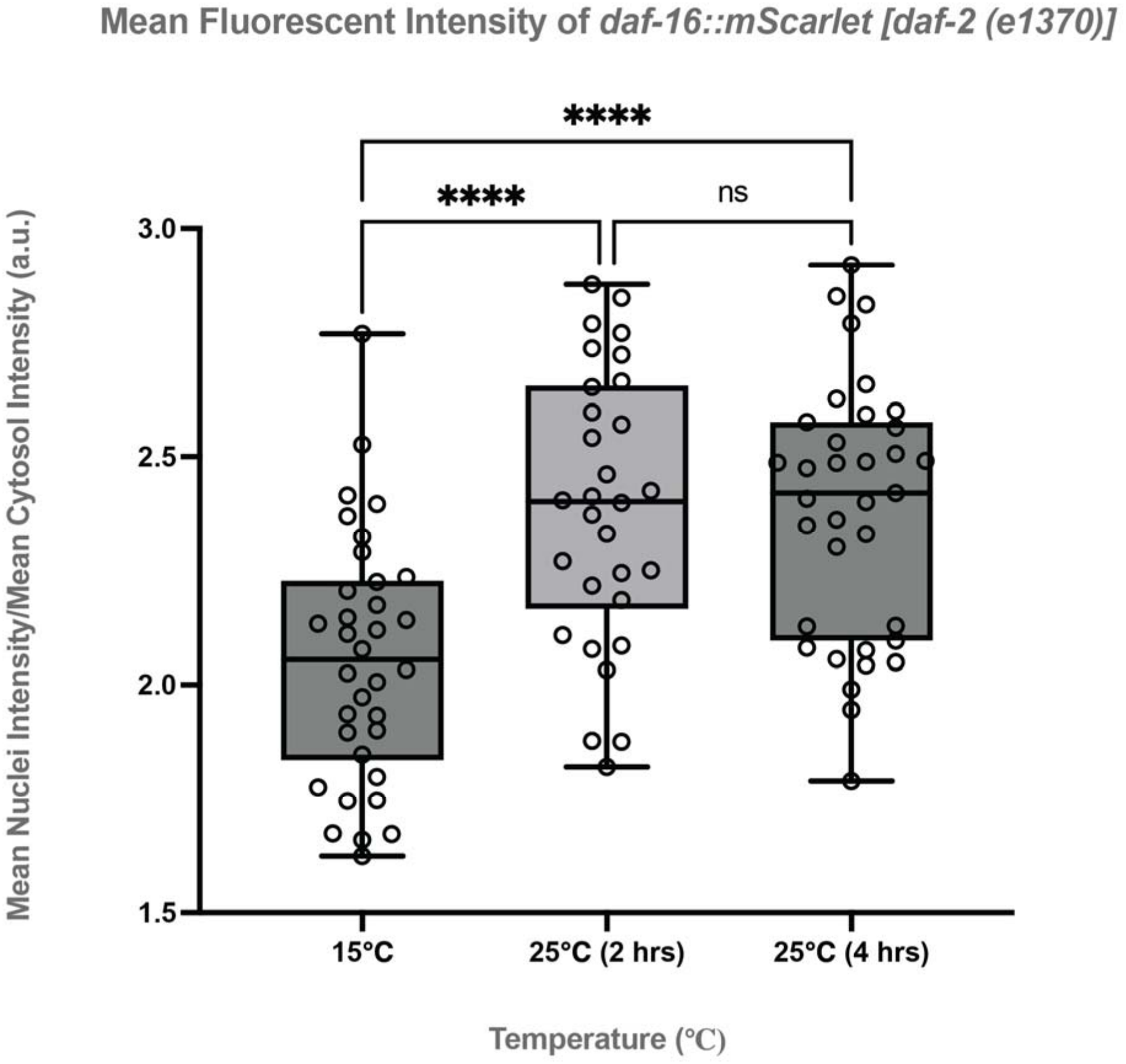
Incubation of daf-2 (e1370) mutants at 25°C increases nuclear localization of DAF-16::mScarlet. DAF-16::mScarlet nuclear localization ratio, calculated as the ratio of mean DAF-16::mScarlet intensity of the nuclei divided by the representative cytoplasmic intensity. X-axis represents incubation time and temperature. Points indicate data from individual animals. Box & whiskers plots indicate quartiles (median, min and max values). P-values are for Brown-Forsythe and Welch’s ANOVA tests and corrected for multiple comparisons using Dunnett’s T3 test across all pairs; >0.05 (ns), <0.05 (*), <0.01 (**), <0.001 (***), <0.0001 (****). n = 30-35 worms per condition.

### DAF-16::mScarlet can return to baseline levels of nuclear localization following recovery at 15°C

We next wanted to determine if returning worms incubated at 25°C for 2 hours back to 15°C would facilitate a recovery in DAF-2 signaling, as measured by a return of nuclear fluorescent intensity of DAF-16::mScarlet to pre-25°C levels. Following 2 hours of incubation at 25°C, we returned the worms to 15°C for lengths of time spanning 10-minute increments before imaging. Quantification suggested that nuclear localization of DAF-16::mScarlet returned to baseline conditions following 1 hour of recovery at 15°C, suggesting that the mutant *daf-2 (e1370)* could recover and resume non-stressed DAF-2/DAF-16 signaling dynamics (Figure 4).

**Figure 4:**
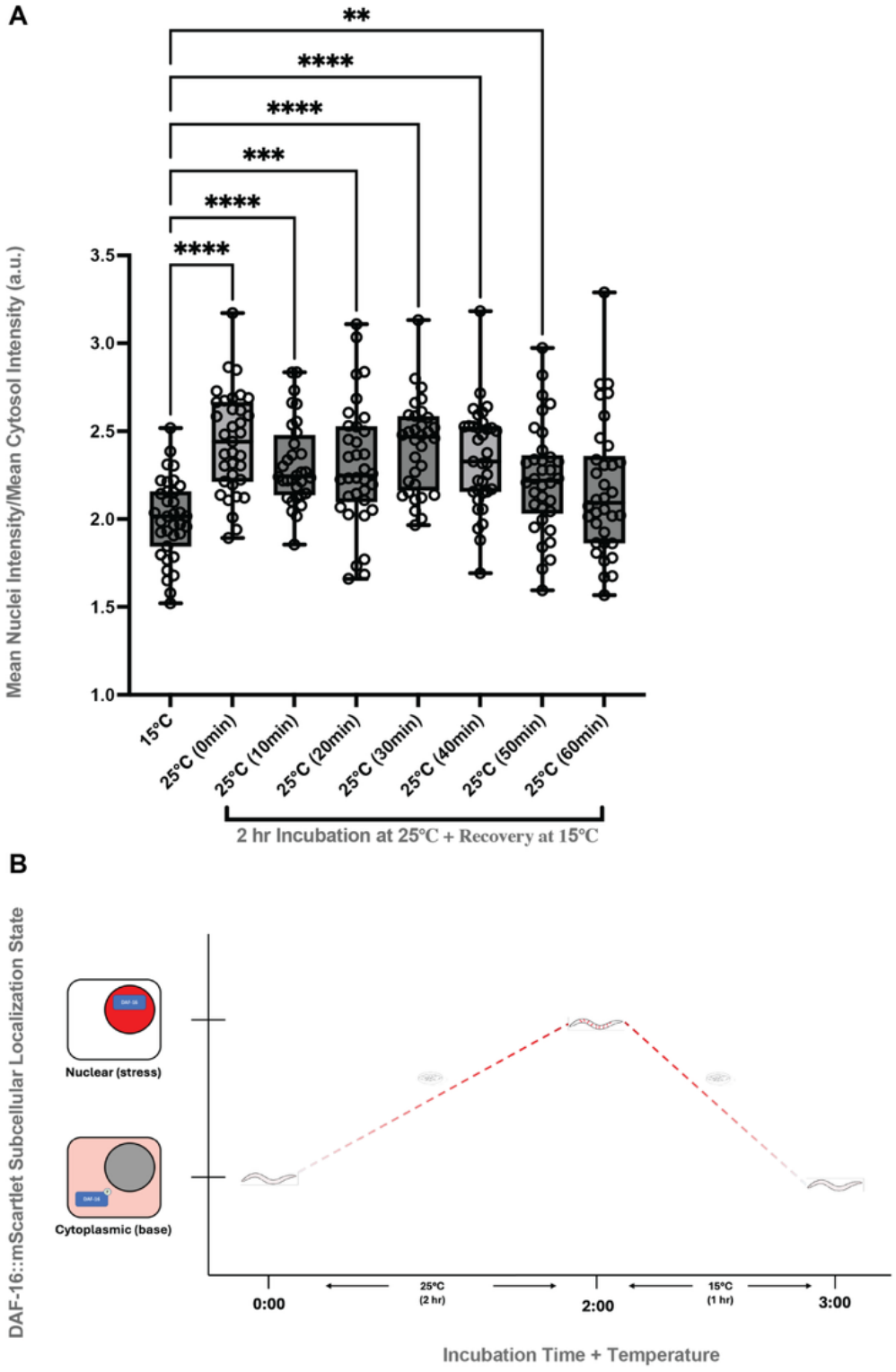
Nuclear-localized DAF-16::mScarlet returns to pre-stressed levels after 30 minutes of incubation at 15°C. [A] DAF-16::mScarlet nuclear localization ratio, calculated as the ratio of mean DAF-16::mScarlet intensity of the nuclei divided by the representative cytoplasmic intensity. Control group was incubated at 15°C, while experimental groups were incubated at 25°C for 2 hours, followed by a period of recovery time at 15°C. Points indicate data from individual animals. Box & whiskers plots indicate median, min and max values. P-values are for Brown-Forsythe and Welch’s ANOVA tests and corrected for multiple comparisons using Dunnett’s T3 test comparing each treatment group to the control group; >0.05 (ns, absent), <0.05 (*), <0.01 (**), <0.001 (***), <0.0001 (****). n = 30-35 worms per condition. [B] DAF-16::mScarlet subcellular localization dynamics. 2 hours of incubation causes the maximum nuclear localization of DAF-16::mScarlet, and 1 hour of recovery at 15°C appears to return values to a pre-stressed state.

### Blue light does not significantly impact subcellular localization of DAF-16::mScarlet

Previous studies have established UV and blue-violet light as physiological stressors to *C. elegans*, with prolonged exposure increasing stress and activating DAF-16 (De Magalhaes Filho et al. 2018). Work from Grusch and colleagues suggested that stimulation of Opto-RTKs required relatively low-intensity blue light in cell culture, with intensities as low as 2.6 µW/mm^2^ being sufficient to stimulate activation (Grusch et al. 2014). Prior to stimulating our Opto-DAF-2, we wanted to verify that this light intensity would not negatively impact DAF-2/DAF-16 signaling during incubation periods.

We incubated *daf-2 (e1370)* mutant worms expressing DAF-16::mScarlet at 25°C for 2 hours. Using optogenetic arenas (see materials and methods), each petri dish was placed on a rig that pulsed blue light 5 seconds on, 5 seconds off, with an intensity of 2.6 µW/mm^2^ for the entire incubation period. To control for any heat generated by the LED boards, all control and test groups were placed on the same rig. The worms exposed to blue light (BL) were placed in a translucent petri dish, while the worms shielded from blue light (No BL), were placed in a blacked-out petri dish. Quantification of DAF-16::mScarlet demonstrated no significant difference in the nuclear localization of DAF-16 in the BL group compared to the No BL group, suggesting that any impact of blue light on DAF-2/DAF-16 signaling was negligible for our incubation periods (Figure 5).

**Figure 5:**
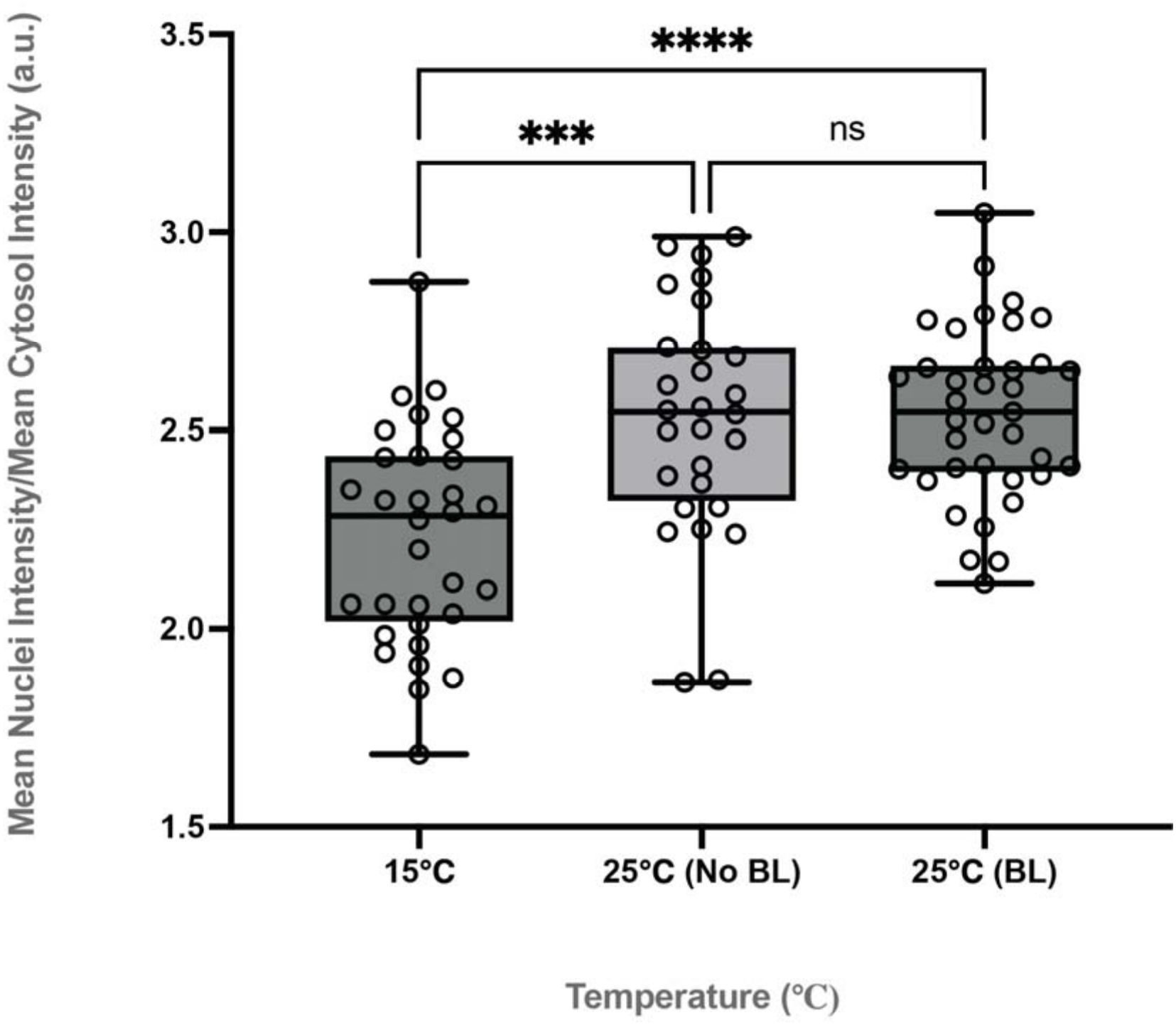
Blue light does not significantly impact subcellular localization of DAF-16::mScarlet in daf-2 (e1370) mutants NOT expressing Opto-DAF-2. DAF-16::mScarlet nuclear localization ratio, calculated as the ratio of mean DAF-16::mScarlet intensity of the nuclei divided by the representative cytoplasmic intensity. Control was incubated at 15°C, and experimental groups were incubated at 25°C for 2 hours either in the presence of blue light (BL) or without blue light (No BL). Points indicate data from individual animals. Box & whiskers plots indicate median, min and max values. P-values are for Brown-Forsythe and Welch’s ANOVA tests and corrected for multiple comparisons using Dunnett’s T3 test across all pairs; >0.05 (ns), <0.05 (*), <0.01 (**), <0.001 (***), <0.0001 (****). n = 28-37 worms per condition.

### Blue light stimulation of Intestinal Opto-DAF-2 prevents nuclear localization of DAF-16::mScarlet at 25°C

In order to determine if Opto-DAF-2 was able to impact subcellular localization of DAF-16::mScarlet, we incubated *daf-2* mutant worms expressing DAF-16::mScarlet and intestinal Opto-DAF-2 expressed via the *Pelt-2* promoter (Note: for all subsequent experiments in this paper, Opto-DAF-2 will reference intestinal expression of the construct via the *Pelt-2::opto-daf-2::gfp* plasmid) for 2 hours at 25°C. As previously observed, the No BL group incubated at 25°C had a significant increase in nuclear accumulation of DAF-16::mScarlet compared to worms incubated at 15°C. Additionally, the group exposed to pulses of BL for the duration of the incubation at 25°C had significantly lower DAF-16::mScarlet nuclear localization than the No BL-group, and not significantly different from the control group incubated at 15°C (Figure 6). This BL experiment suggested that intestinal expression and stimulation of Opto-DAF-2 was sufficient to prevent nuclear localization of intestinal DAF-16::mScarlet in worms incubated at the nonpermissive temperature of 25°C.

**Figure 6:**
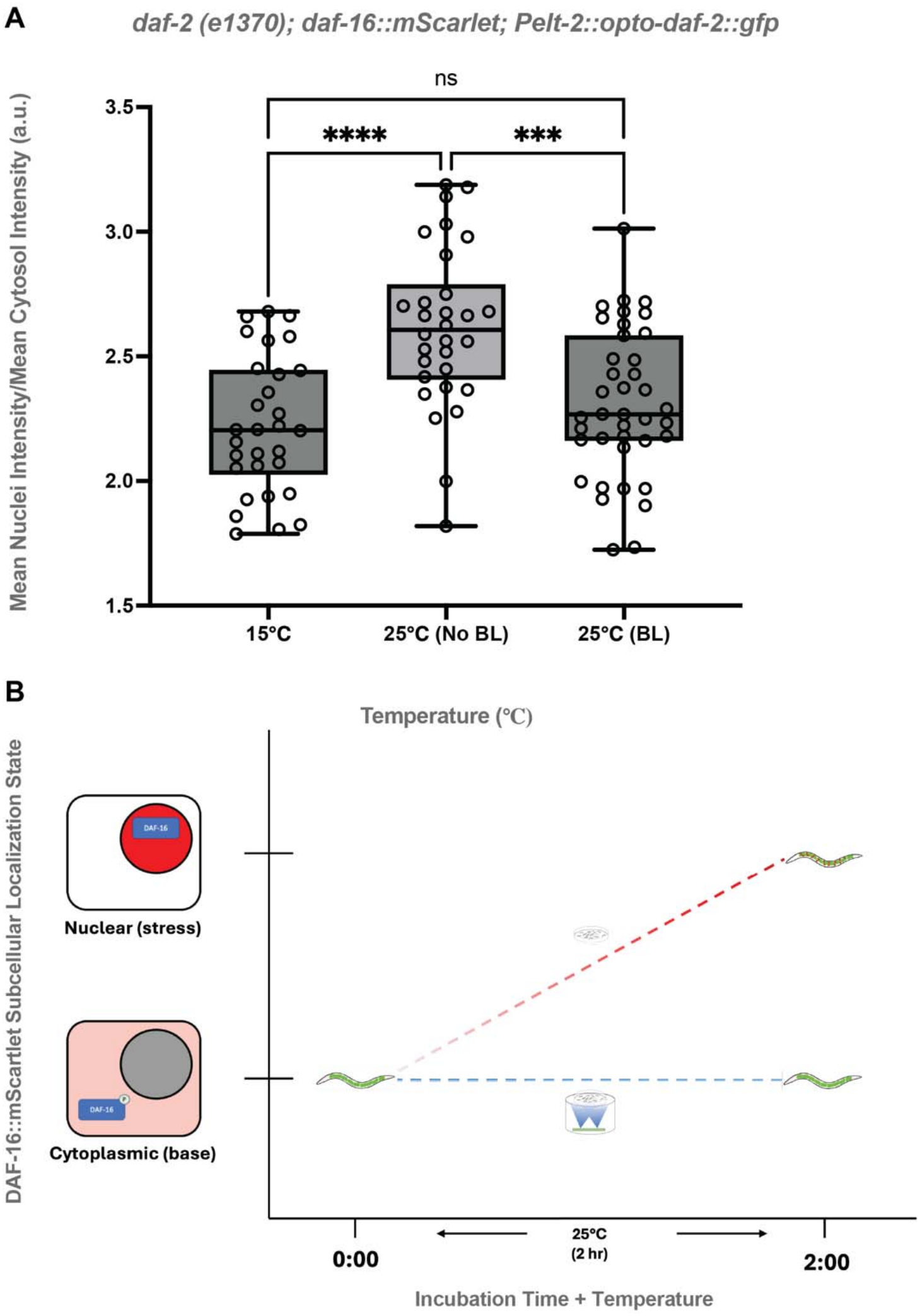
Blue light stimulation of Intestinal Opto-DAF-2 prevents nuclear localization of DAF-16::mScarlet at 25°C. [A] DAF-16::mScarlet nuclear localization ratio, calculated as the ratio of mean DAF-16::mScarlet intensity of the nuclei divided by the representative cytoplasmic intensity. All worms are in *daf-2 (e1370)* mutant background, expressing *daf-16::mScarlet* and *Pelt-2::opto-daf-2::gfp*. Control was incubated at 15°C, and experimental groups were incubated at 25°C for 2 hours either in No BL or BL. BL intensity of 2.6 µW/mm^2^ was used during the duration with a 5 second on/off cycle. Points indicate data from individual animals. Box & whiskers plots indicate median, min and max values. P-values are for Brown-Forsythe and Welch’s ANOVA tests and corrected for multiple comparisons using Dunnett’s T3 test across all pairs; >0.05 (ns), <0.05 (*), <0.01 (**), <0.001 (***), <0.0001 (****). n = 30-39 worms per condition. [B] A proposed visualization of the impact of *Pelt-2::opto-daf-2::gfp* on DAF-16::mScarlet subcellular localization dynamics. 2 hours of incubation at 25°C causes the maximum nuclear localization of DAF-16::mScarlet in the absence of blue light (red dashed line), and constant BL pulses for the duration of the 2-hour incubation at 25°C appears to prevent nuclear localization of DAF-16::mScarlet (blue dashed line).

### Intestinal Opto-DAF-2 prevents nuclear localization of DAF-16::mScarlet at 25°C at significantly lower light intensities

Prior work with Opto-RTKs in cell cultures used a light intensity range of 1.7-2.5 µW/mm^2^ (Grusch et al. 2014). While our previous experiments suggested that this intensity of blue light did not have a significant impact on DAF-2/DAF-16 signaling during the multiple-hour incubation, we were interested in determining the minimum intensity of blue light with which Opto-DAF-2 could be stimulated. We exposed *daf-2* mutants expressing intestinal Opto-DAF-2 to the same 2-hour incubation period at 25°C, but each group was exposed to different blue light intensities ranging from 0.01-40 µW/mm^2^. Our results suggest that Opto-DAF-2 still responds to and is similarly stimulated by blue light as low as 0.1 µW/mm^2^. Additionally, increasing the intensity beyond 2.6 µW/mm^2^ did not further reduce subcellular localization of DAF-16::mScarlet (Figure 7). Based on these findings, for remaining experiments examining DAF-16::mScarlet subcellular localization, nematodes in BL conditions were exposed to blue light at an intensity of 0.1 µW/mm^2^.Blue light stimulation of intestinal Opto-DAF-2 reverts nuclear localization of DAF-16::mScarlet to pre-stressed levels at 25°C.

**Figure 7:**
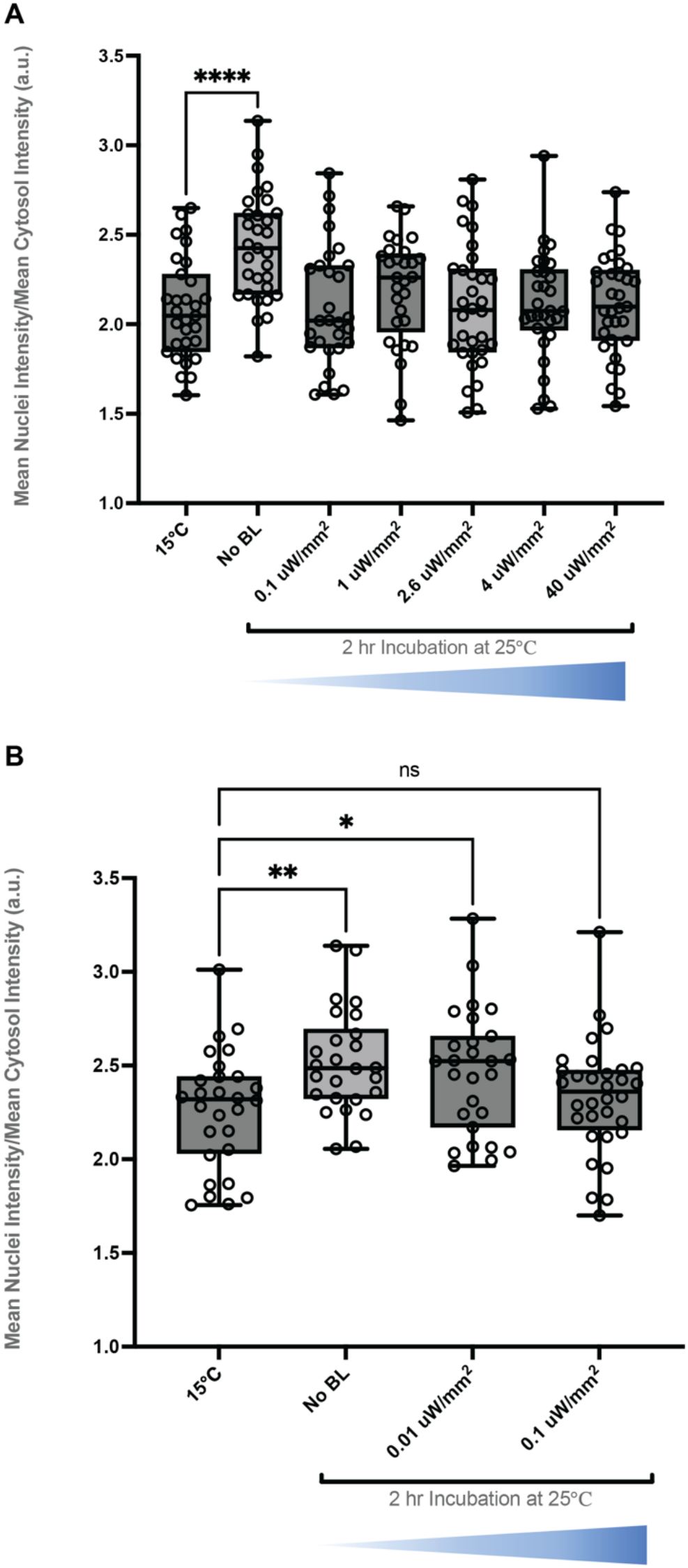
Lower-intensity BL stimulation of intestinal Opto-DAF-2 is still sufficient to prevent nuclear localization of DAF-16::mScarlet. [A] DAF-16::mScarlet nuclear localization ratio. All worms are in *daf-2 (e1370)* mutant background, expressing *daf-16::mScarlet* and *elt-2::opto-daf-2::gfp*. Control was incubated at 15°C, and experimental groups were incubated at 25°C for 2 hours either in No BL or in varying intensities of BL. Each blue light intensity used the same 5 second on/off cycle for the duration of incubation. Points indicate data from individual animals. Box & whiskers plots indicate median, min and max values. P-values are for one-way ANOVA, corrected for multiple comparisons using Dunn’s test comparing each treatment to the control group; >0.05 (ns, absent), <0.05 (*), <0.01 (**), <0.001 (***), <0.0001 (****). n = 29-33 worms per condition. [B] Same experimental conditions outlined in [A], but with lower BL intensities. Points indicate data from individual animals. Box & whiskers plots indicate median, min and max values. P-values are for one-way ANOVA, corrected for multiple comparisons using Dunn’s test; >0.05 (ns), <0.05 (*), <0.01 (**), <0.001 (***), <0.0001 (****). n = 26-32 worms per condition.

Our previous experiments suggested that in *daf-2 (e1370)* mutants, 1 hour of recovery at 15°C was sufficient to recover DAF-16::mScarlet subcellular localization to levels prior to 2 hours of incubation at 25°C. While our initial blue light experiments with Opto-DAF-2 suggested that the construct could prevent nuclear localization of DAF-16::mScarlet in response to incubation at 25°C, we next wanted to determine if Opto-DAF-2 could reverse nuclear localization back to pre-stress levels, similar to 1 hour recovery at 15°C. To test this, *daf-2* mutants expressing intestinal Opto-DAF-2 were incubated at 25°C for 2 hours and were then exposed to increasing increments of BL exposure ranging from 10 minutes to 1 hour, with continued incubation at 25°C. Our results suggest that DAF-16::mScarlet subcellular localization reduced to non-stressed levels following 30 minutes or more of BL exposure (Figure 8). This suggests that not only can Opto-DAF-2 reverse nuclear localization of DAF-16::mScarlet, but it can do so at a rate twice as fast as endogenous recovery of mutant *daf-2 (e1370)* signaling.

**Figure 8:**
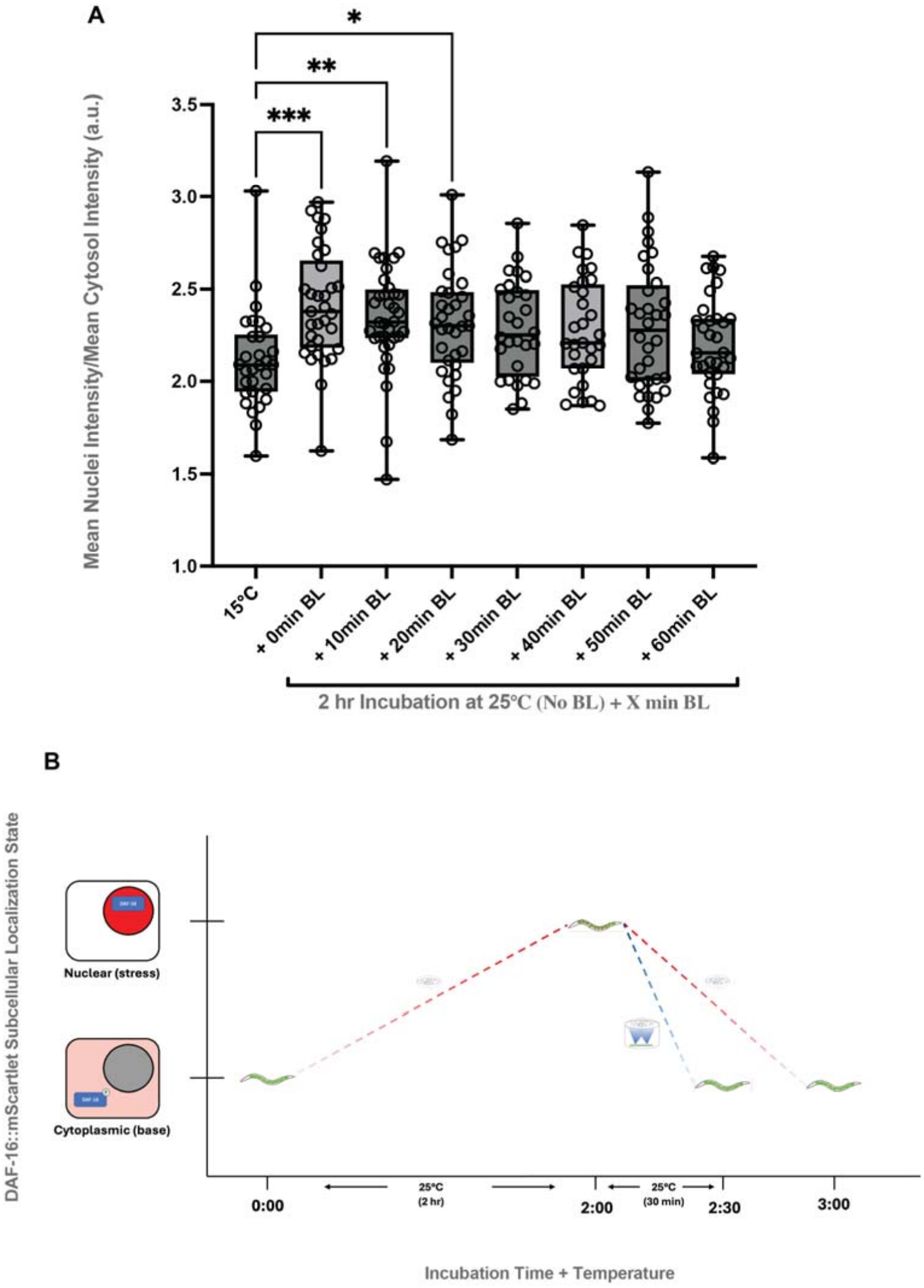
30 minutes of BL stimulation reverses peak nuclear localization of DAF-16::mScarlet. [A] DAF-16::mScarlet nuclear localization ratio. All worms are in *daf-2 (e1370)* mutant background, expressing *daf-16::mScarlet* and *elt-2::opto-daf-2::gfp*. Control was incubated at 15°C, and experimental groups were incubated at 25°C for 2 hours in No BL, followed by a set period of 0.1 µW/mm^2^ BL (+ X minutes), while still at 25°C. BL was pulsed as a 5 seconds on/off cycle during BL exposure. Points indicate data from individual animals. Box & whiskers plots indicate median, min and max values. P-values are for Brown-Forsythe and Welch’s ANOVA tests and corrected for multiple comparisons using Dunnett’s T3 test comparing each treatment group to the control group; >0.05 (ns, absent), <0.05 (*), <0.01 (**), <0.001 (***), <0.0001 (****). n = 28-36 worms per condition. [B] A proposed visualization of the impact of *Pelt-2::opto-daf-2::gfp* on DAF-16::mScarlet subcellular localization dynamics. 2 hours of incubation at 25°C causes the maximum nuclear localization of DAF-16::mScarlet in the absence of blue light (red dashed line), and 30 minutes of BL pulses at 25°C appears to return values to a pre-stressed state (blue dashed line). This is twice as fast as recovery in the absence of Opto-DAF-2, where 1 hour of recovery at 15°C appears to return values to a pre-stressed state (declining red dashed line).

### Colocalization analysis suggests Opto-DAF-2 impacts DAF-16::mScarlet subcellular localization non-cell autonomously

Transgenic expression of plasmids via extrachromosomal assays can result in variance of penetrance and expression strength, as arrays are lost mitotically (Mariol et al. 2013). Intestinal expression of Opto-DAF-2 often resulted in mosaic expression of GFP in the intestinal cells of nematodes. We hypothesized that, if Opto-DAF-2 affects DAF-16 subcellular localization in a cell-autonomous manner, we would expect intestinal cells with higher GFP fluorescent intensity—and therefore increased Opto-DAF-2 expression- would have lower DAF-16::mScarlet fluorescent intensity compared to cells with lower GFP intensity. We quantified and examined these fluorescent levels in *daf-2* mutants expressing Opto-DAF-2 that had been incubated for 2 hours at 25°C and were subsequently exposed to BL for 30 minutes. Our results suggest that there is no strong correlation between the intensity levels of GFP and mScarlet expression (Figure 9), suggesting that intestinal Opto-DAF-2 acts on subcellular localization of DAF-16::mScarlet in a non-cell autonomous manner.

**Figure 9:**
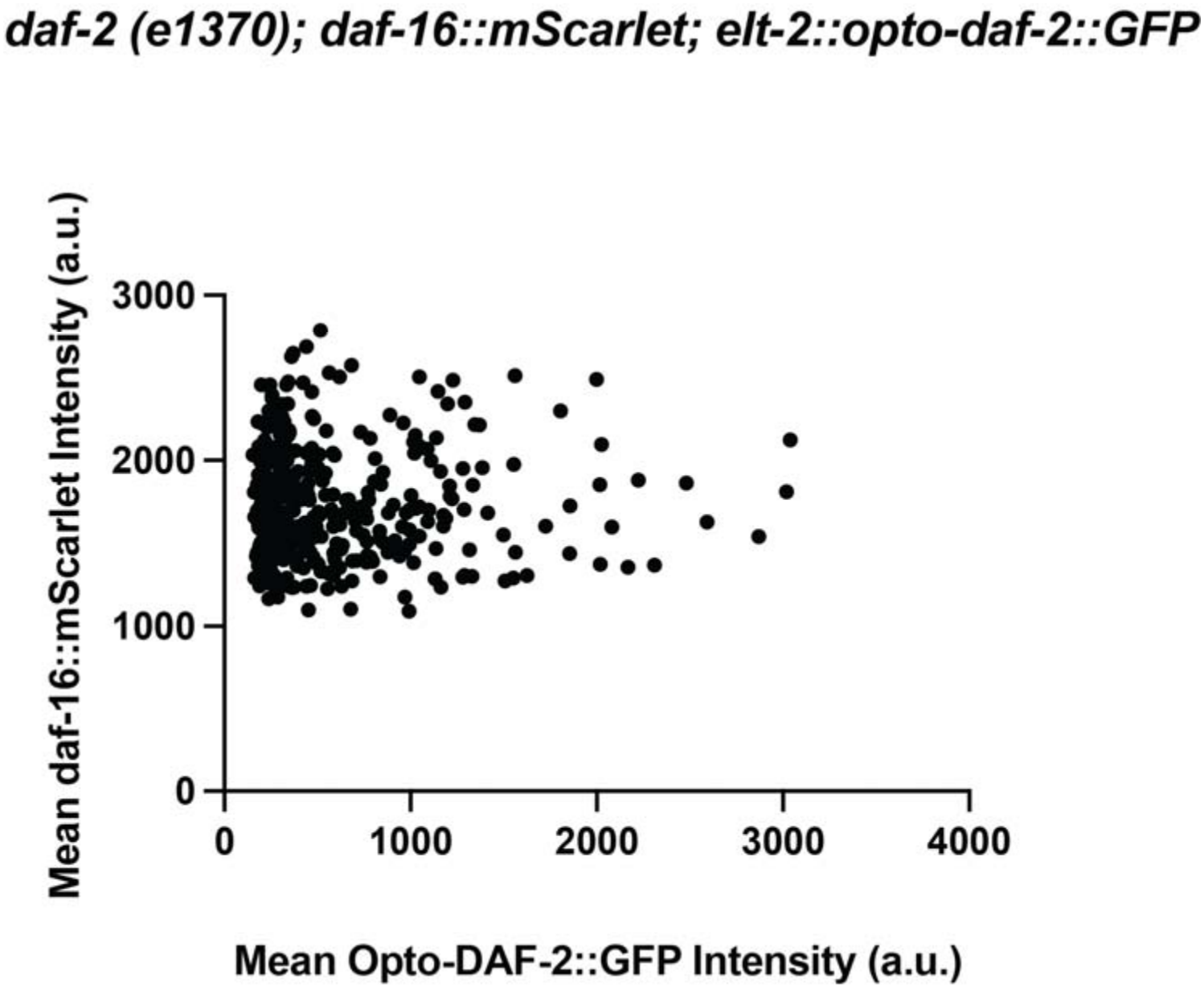
Opto-DAF-2 impacts DAF-16::mScarlet subcellular localization non-cell autonomously. Scatterplot of the mean GFP and nuclear mScarlet fluorescent intensity of *daf-2 (e1370)* mutants expressing DAF-16::mScarlet and *elt-2::opto-daf-2::gfp*. Each point represents the ROI of a single nucleus from an intestinal cell in a worm incubated at 25°C for 2 hours, followed by 30 minutes BL stimulation at 0.1 µW/mm^2^. n = 30 worms.

### Further examination of timing of BL stimulation and impact on DAF-16::mScarlet subcellular localization

In cell culture, some Opto-RTKs dimerize and phosphorylate their signaling cascades following as little as 1 minute of blue light stimulation, with phosphorylation of the receptor returning to pre-stimulation levels within 5 minutes of darkness (Grusch et al. 2014). To gain a better understanding of the activation and cessation dynamics of Opto-DAF-2, we altered the timing windows of BL activity during 25°C incubation in *daf-2 (e1370)* mutants.

Initially, we maintained the same 2-hour incubation period at 25°C. However, instead of exposing nematodes to 30 minutes of BL stimulation following this period, we included the 30-minute window during the 2-hour incubation. When animals were exposed to blue light during the first 30 minutes of the 2-hour period, subsequent quantification resulted in DAF-16::mScarlet subcellular localization similar to animals incubated at 15°C (Figure 10). However, when we repeated this experiment, but shifted the BL window to the last 30 minutes of the 2-hour incubation period, we observed DAF-16::mScarlet nuclear localization that was higher than the 15°C control (Figure 10). This result suggests that 30 minutes of BL stimulation is sufficient to prevent DAF-16 nuclear localization for at least 1.5 hours, but that it is insufficient to reverse the localization once that has occurred. This is consistent with the mode of action of DAF-2: it decreases the rate of nuclear entry, but does not necessarily impact the rate of nuclear exit. However, after 2-5 hours of no BL, post 30 minutes of BL exposure, nuclear localization has returned to no stimulation levels, indicating the effects of Opto-DAF-2::GFP signaling on DAF-16 nuclear localization last for a maximum of 1.5 hours.

**Figure 10:**
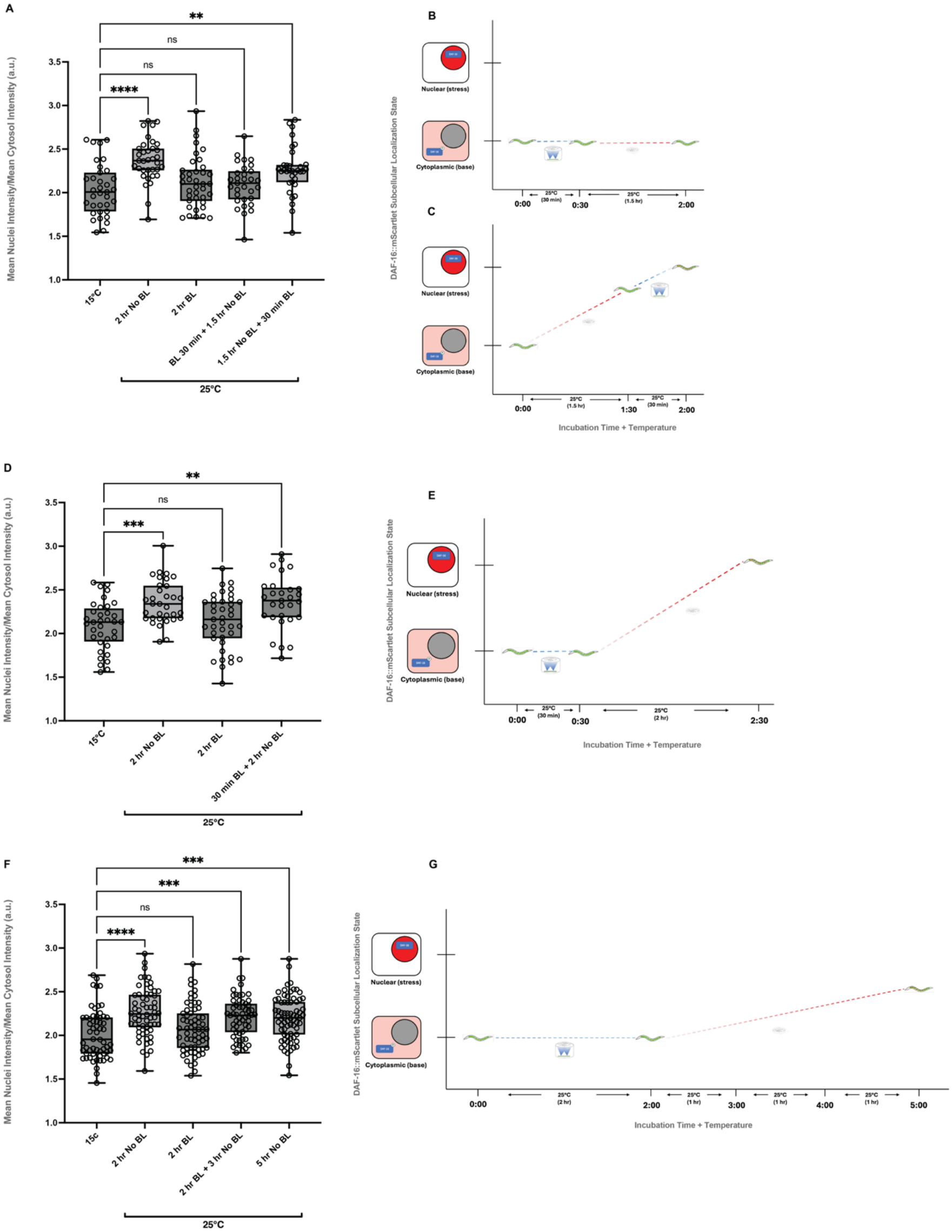
Timing of Opto-DAF-2 stimulation is imperative for its ability to regulate DAF-16::mScarlet subcellular localization. [A, D, F] DAF-16::mScarlet nuclear localization ratio. All worms are in *daf-2 (e1370)* mutant background, expressing *daf-16::mScarlet* and *elt-2::opto-daf-2::gfp*. Control was incubated at 15°C. [A] Experimental groups were exposed to 30 min BL either before or after 1.5 hr of No BL. [D] Experimental group was exposed to 30 min BL followed by 2 hr No BL. [F] Experimental group was exposed to 2 hours BL followed by 3 hours No BL. Intensity for all experiments was 0.1 µW/mm^2^, while worms were still at 25°C. BL was pulsed as a 5 seconds on/off cycle during BL exposure. Points indicate data from individual animals. Box & whiskers plots indicate median, min and max values. P-values are for Brown-Forsythe and Welch’s ANOVA tests and corrected for multiple comparisons using Dunnett’s T3 test comparing each treatment group to the control group; >0.05 (ns), <0.05 (*), <0.01 (**), <0.001 (***), <0.0001 (****). [A] n = 31-38 worms per condition. [D] n = 29-39 worms per condition. [F] n = 59-72 worms per condition. [B, C] Proposed visualizations of the impact of *Pelt-2::opto-daf-2::gfp* on DAF-16::mScarlet subcellular localization dynamics based on results from [A]. [E] Proposed visualization of the results from [D]. [G] Proposed visualization of the results from [F]. Blue dashed lines represent periods of 25°C with BL. Red dashed lines represent 25°C incubation periods with No BL.

### Acute heat shock increases transcription and translation of *Phsp-16.2::mCherry* in *daf-2 (e1370)* mutants

Experiments from Veuthey and colleagues demonstrated that, following exposure to acute heat stress, *ins-3* null mutant nematodes showed a significant increase in fluorescent expression of *Phsp-16.2::gfp* compared to a wildtype control (Veuthey et al. 2024). We wanted to determine if using a *Phsp-16.2* fluorescent reporter line and acute heat stress would serve as an orthogonal approach to assessing the functionality of Opto-DAF-2. Because our Opto-DAF-2 construct already contained a GFP fluorescent reporter, we opted to instead use a *Phsp-16.2::mCherry* fluorescent reporter(Veuthey et al. 2024).

After mild acute heat stress at 35°C for 15 minutes, *daf-2 (e1370)* mutants exhibited significantly increased fluorescence of intestinal PHSP-16.2::mCherry compared to the non-stressed control (Figure 11). These results indicated that quantification of PHSP-16.2::mCherry could be utilized to examine downregulation of DAF-2 signaling in response to mild heat stress.

**Figure 11:**
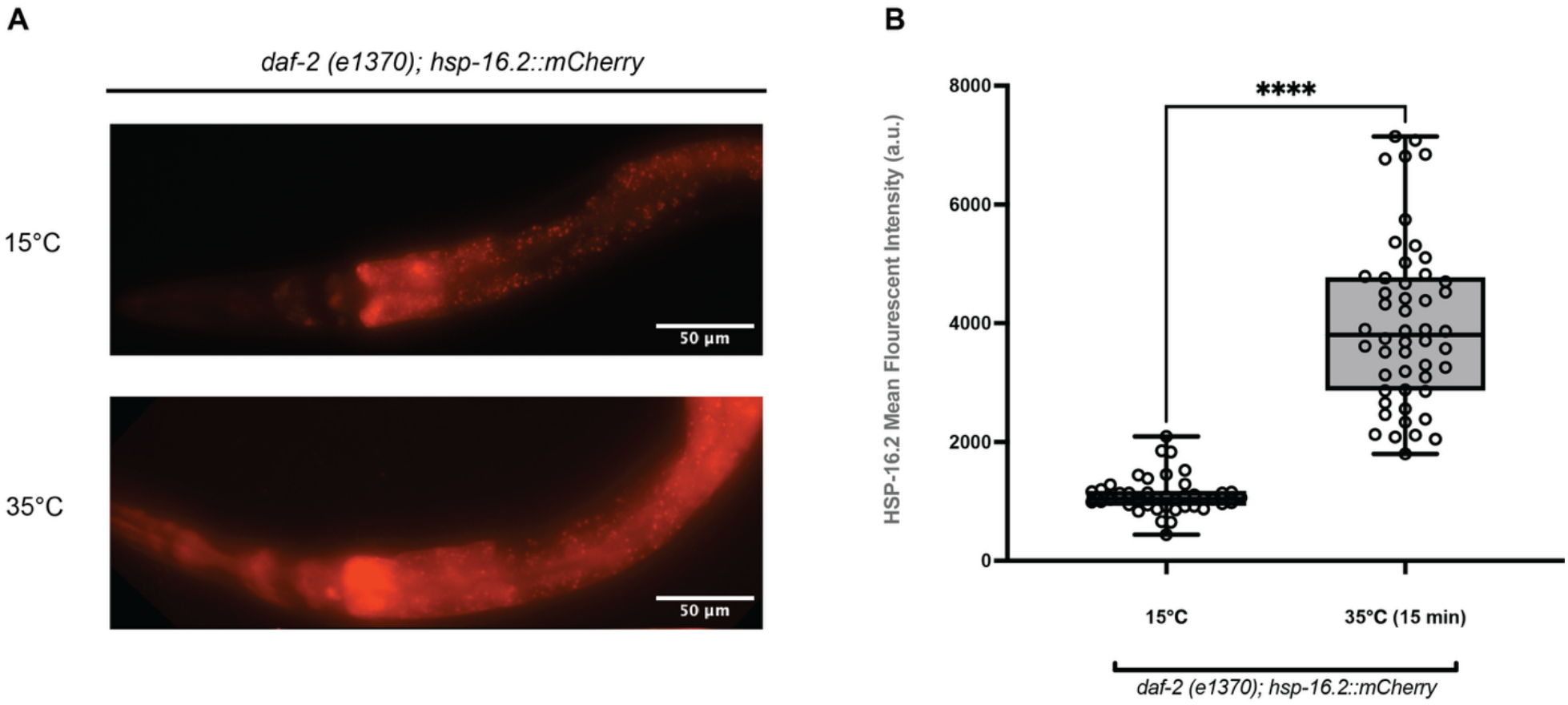
Acute heat stress increases PHSP-16.2::mCherry fluorescence in daf-2 (e1370) mutants. [A] Representative fluorescence images (40x) of worms expressing *Phsp-16.2::mCherry* in *daf-2 (e1370)* background after incubation at 15°C or following short heat exposure (35°C for 15 minutes) and 70 minutes recovery at 20°C. [B] Mean fluorescent intensity of intestinal PHSP-16.2::mCherry. Control group was incubated at 15°C, while experimental group received acute heat stress at 35°C for 15 minutes followed by recovery at 20°C for 70 minutes. Points indicate data from individual animals. Box & whiskers plots indicate median, min and max values. P-values are for Welch’s two-tailed t-test; >0.05 (ns), <0.05 (*), <0.01 (**), <0.001 (***), <0.0001 (****). n = 42-50 worms per condition.

### Stimulation of intestinal Opto-DAF-2 partially reduces transcription and translation of *Phsp-16.2::mCherry* in response to heat stress

Intestinal recovery of *ins-3* in *ins-3* mutants resulted in a decrease in overall fluorescent expression of PHSP-16.2::GFP (Veuthey et al. 2024). While it is hypothesized that INS-3 acts on DAF-2 signaling systemically in worms during a flight response, we were interested in determining if intestinal stimulation of Opto-DAF-2 was sufficient to reduce fluorescent expression of PHSP-16.2::mCherry. We crossed worms expressing *Phsp-16.2::mCherry* into a *daf-2 (e1370); Pelt-2::opto-daf-2::gfp* background. Prior to heat stress experiments, we observed that the basal fluorescence of PHSP-16.2::mCherry was notably brighter in some intestinal cells compared to worms that were not expressing intestinal Opto-DAF-2 (Figure 12A). Typically, this increased fluorescence was present primarily in intestinal cells that appeared to have relative overexpression of GFP fluorescence from Opto-DAF-2. We verified that this increase in red-field fluorescence was not due to bleed-through from GFP fluorescence.

**Figure 12:**
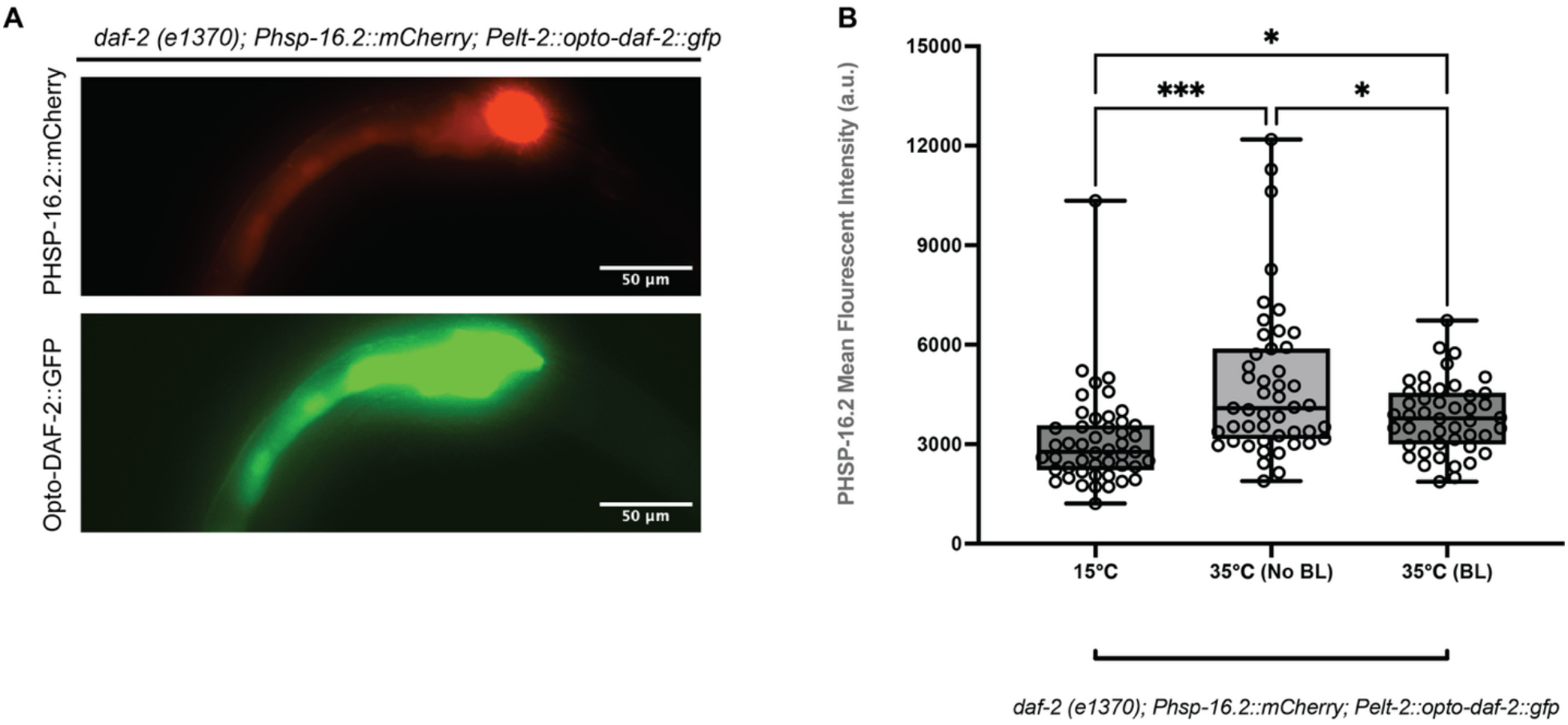
Stimulation of intestinal Opto-DAF-2 reduces increase of PHSP-16.2::mCherry fluorescence in response to acute heat stress. [A] Representative fluorescence images (40x) of bright patches of mCherry fluorescence in worms expressing *Phsp-16.2::mCherry* and *Pelt-2::opto-daf-2::gfp* in *daf-2 (e1370)* background, incubated at 15°C. [B] Mean fluorescent intensity of intestinal PHSP-16.2::mCherry. Control group was incubated at 15°C, while experimental groups were incubated at 20°C for 30 minutes, then moved to 35°C for 15 minutes followed by recovery at 20°C for 70 minutes. During each step, the experimental groups were incubated either in the presence of (BL) or absence of (No BL) blue light. BL intensity of 2.6 µW/mm^2^ was used during the duration with a 5 second on/off cycle. Points indicate data from individual animals. Box & whiskers plots indicate median, min and max values. P-values are for Brown-Forsythe and Welch’s ANOVA tests and corrected for multiple comparisons using Dunnett’s T3 test across all pairs; >0.05 (ns), <0.05 (*), <0.01 (**), <0.001 (***), <0.0001 (****). n = 46-47 worms per condition.

Previous BL experiments with intestinal Opto-DAF-2 suggested that 30 minutes of BL stimulation was sufficient to reach maximal signaling activity of the construct (Figure 8A), so prior to 15 min 35°C heat stress, we exposed the BL experimental group to 30 minutes of BL pulses of 5 seconds on, 5 seconds off, at 2.6 µW/mm^2^. Quantification of intestinal PHSP-16.2::mCherry fluorescence demonstrated a significant reduction of fluorescent intensity in the worms exposed to BL before, during, and after heat stress compared to the No BL heat stress condition (Figure 12B). However, fluorescent intensity of the BL-treated worms was still elevated compared to the control group incubated at 15°C. These results suggest that intestinal expression and stimulation of Opto-DAF-2 is partially sufficient to prevent heat stress-mediated transcription and translation of *Phsp-16.2::mCherry*.Stimulation of Opto-DAF-2 partially inhibits cytoprotective mechanisms during heat stress

We next wanted to determine if stimulation of Opto-DAF-2 was sufficient to impair the cytoprotective mechanisms granted by reduced DAF-2 signaling. In Veuthey and colleagues’ previous work, *ins-3* mutant worms exhibited a higher overall survival percentage compared to wildtype worms exposed to heat stress. Exogenous rescue of *ins-3* in the intestines and via the endogenous *Pins-3* promoter were both sufficient to lower the survival percentage of these mutants to wildtype levels, suggesting that INS-3 in the intestine modulates the stress response (Veuthey et al. 2024).

If stimulation of Opto-DAF-2 was sufficient to phenocopy deficient DAF-2 signaling in *daf-2 (e1370)* mutants during heat stress, we would expect intestinal and/or somatic expression of Opto-DAF-2 to be sufficient to reduce the survival percentage of *daf-2 (e1370)* mutant worms to wildtype levels. To test this, we made modifications to the heat stress assay used by Veuthey and colleagues. In their heat stress assay, they exposed worms to 35°C for 4 hours by placing zip-lock bags containing parafilm-sealed plates into an equilibrated water bath. Because Opto-DAF-2 requires blue light stimulation from our optogenetic rig, we instead opted to use a VWR BOD Refrigerated Incubator set to 35°C for heat stress incubation. To account for the time required for the incubator to reestablish a temperature of 35°C following opening, we increased the incubation period for heat stress from 4 hours to 5. BL animals were exposed to 5 seconds on, 5 seconds off pulses of 2.6 µW/mm^2^ blue light. There was a significant increase in survival of *daf-2 (e1370)* mutants compared to wildtype worms, suggesting that reduction in DAF-2 signaling due to the mutation increased cytoprotection similar to the *ins-3* mutation (Figure 13A).

**Figure 13:**
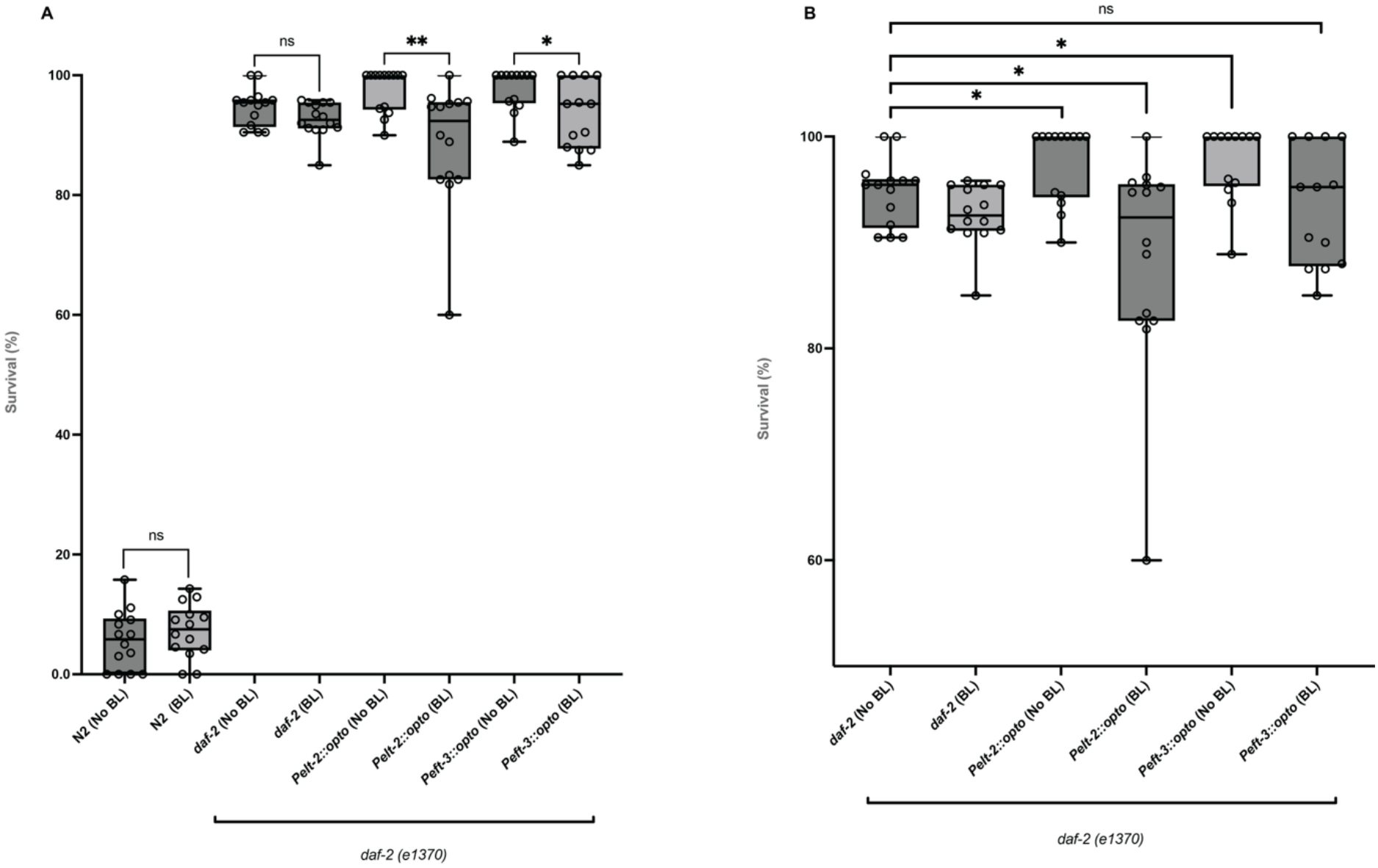
Opto-DAF-2 stimulation partially reduces prolonged heat shock survivability in daf-2 (e1370) mutants. [A] Survival percentages of worms in N2 background, or *daf-2 (e1370)* mutant background, expressing *opto-daf-2::gfp* driven by *Pelt-2* (intestinal) or *Peft-3* (somatic) promoters. Worms were incubated for 14 hours at 20°C, then moved to 35°C for 5 hours—where they received blue light (BL) or no blue light (No BL) stimulation, and were then moved back to 20°C for 20 hours to recover. Points indicate survival ratios for individual repeated trials. Box & whiskers plots indicate median, min and max values. P-values are for individual Welch’s two-tailed t-test; >0.05 (ns), <0.05 (*), <0.01 (**), <0.001 (***), <0.0001 (****). n = 14 total trials, 20-30 worms for each condition per trial. [B] Same data presented in [A], but with additional comparisons of each experimental survival percentage to *daf-2* (No BL) condition. P-values are for individual Welch’s one-tailed t-tests; >0.05 (ns), <0.05 (*), <0.01 (**), <0.001 (***), <0.0001 (****).

Blue light stimulation had no significant impact on wildtype or *daf-2 (e1370)* mutants not expressing Opto-DAF-2, suggesting that no additional stress was imposed as a result of acute, lower-intensity BL exposure (Figure 13A). A higher survival percentage was observed in Opto-DAF-2; *daf-2 (e1370)* animals when compared to *daf-2 (e1370)* alone. However, Opto-DAF-2 stimulation of intestinal tissue did decrease survival compared to the unstimulated control (Figure 13B), suggesting that BL stimulation of intestinal Opto-DAF-2 is able to partially reduce heat stress-oriented cytoprotection conferred by reduced DAF-2 signaling.

## Discussion

We have introduced a first-generation optogenetically-inducible IGF receptor in *Caenorhabditis elegans*, which, when stimulated with blue light, influences downstream pathways associated with DAF-2. Our analysis of DAF-16::mScarlet subcellular localization suggests that stimulation of Opto-DAF-2 can phenocopy endogenous temperature-sensitive DAF-2/DAF-16 signaling on a timescale twice as quick as endogenous signaling, but it appears to have unintended effects on signaling beyond subcellular localization of DAF-16.

It is worth noting that stimulation of Opto-DAF-2 was compared to functional signaling of a mutant variant of DAF-2. In very preliminary imaging, we observed that worms expressing *daf-16::mScarlet* in an otherwise wildtype background typically had comparatively dimmer intestinal nuclei compared to *daf-2 (e1370)* mutants at 15°C. Similar findings were observed in Roy and colleagues’ work, which generated the endogenously tagged *daf-16::mScarlet* line (Roy et al. 2022). Attempting to compare intestinal subcellular localization of DAF-16::mScarlet in an otherwise wildtype background would prove difficult, as being able to visualize the intestinal nuclei, let alone quantify them, would be quite difficult without high-intensity laser exposure.

This difficulty highlights another challenge we faced with this assay: quantifying fluorescence of endogenously tagged proteins is often lower compared to transgenic expression, as was observed previously for the DAF-16::GFP strains we used (Roy et al. 2022; Demirbas et al. 2023). We were able to circumvent this challenge by using a higher intensity of fluorescent light for much shorter periods of time and quantification of intestinal cells—which are reasonably larger than most other cells of interest. Even so, the intestinal cells of *daf-2* mutants we imaged often contained high amounts of gut autofluorescence and buildup of lipid granules in the cytoplasm (Pincus et al. 2016), which required careful choice of cytoplasmic regions that lacked these granules to accurately compare background fluorescence to nuclei which lacked these granules.

The slower kinetics of Opto-DAF-2 rescue of DAF-16 after it had already been localized to the nucleus is likely due to the kinetics of DAF-16 nuclear exit. In order for nuclear-localized DAF-16 to be exported from the nucleus, kinases AKT-1 and AKT-2 must be localized to the nucleus, where they can phosphorylate DAF-16, increasing its binding affinity for the 14-3-3 protein FTT-2, which enhances its recognition by nuclear export machinery (Wang and Brattain 2006; Li et al. 2007; Goren et al. 2008). Activated DAF-2 leads to cytoplasmic retention of cytosolic DAF-16 via phosphorylation. Additionally, in response to varied intensities and durations of stressors, intestinal extrachromosomal DAF-16::GFP undergoes different types of stochastic pulses, moving from the nucleus to the cytoplasm (Demirbas et al. 2023). Additional experimentation is required to determine the timescale in which these pulses can be disrupted or reversed by removal of the causal stressors.

Elevated PHSP-16.2::mCherry fluorescence in Opto-DAF-2 animals suggests that there may be a downregulation of DAF-2 signaling occurring in the intestinal cells where overexpression of Opto-DAF-2 is occurring. It is possible that this, or general overexpression of Opto-DAF-2, results in a reduction of IGF signaling in a dominant-negative fashion (Zhang et al. 2017). Previous studies examining direct overexpression of DAF-2 are quite limited. Work from Martinez and colleagues examined DAF-2b, a non-signaling isoform of DAF-2 that modulates IGF signaling by sequestration of ILPs (Martinez et al. 2020). They observed that overexpression of *daf-2b* resulted in a variety of phenotypic outcomes depending on the context in which the overexpression took place, leading them to hypothesize that DAF-2b impacts IGF signaling by sequestering ILPs. However, our Opto-DAF-2 lacks a ligand-binding domain, or any extracellular domain for that matter, so it is unlikely to be directly sequestering ILPs. That said, since Opto-DAF-2 lacks a ligand binding domain, if it associates with native DAF-2, it could disrupt its ligand-binding ability.

Our prolonged 5-hour heat stress assay provided additional insight into the capabilities of Opto-DAF-2. Similar to our observations using the PHSP-16.2::mCherry fluorescent reporter, overexpression of intestinal and somatic Opto-DAF-2 appears to negatively impact IGF signaling in the absence of BL. Compared to *daf-2 (e1370)* mutants, the survival percentages of unstimulated intestinal or somatic Opto-DAF-2 were higher. It is possible that the abundance of Opto-DAF-2 results in downregulation of IGF signaling in a dominant-negative fashion. However, in mutants expressing intestinal Opto-DAF-2 that were exposed to BL, their survival percentage was significantly lower than non-Opto-DAF-2 *e1370* mutants. This suggests that BL stimulation of intestinal Opto-DAF-2 can stimulate IGF signaling, resulting in a reduction of cytoprotection for the worm.

However, it is worth noting that BL-stimulated worms expressing somatic Opto-DAF-2 via the *Peft-3* promoter did not have a lower survival percentage compared to *daf-2 (e1370)* mutants. Generally, expression of somatic Opto-DAF-2::GFP fluorescence appears much dimmer relative to intestinal expression via the *Pelt-2* promoter. We have encountered several issues maintaining worms expressing the *Peft-3* version of Opto-DAF-2, including issues with fertility and constitutive dauer formation. It is possible that tissue-specific silencing of transgene expression has occurred in this line, and this reduction in intestinal Opto-DAF-2 reduced the potency of its impact on IGF signaling in the intestinal cells of the worm. While additional experiments will be required to further parse out the signaling dynamics and limitations of Opto-DAF-2, our results suggest that this first-generation variant of Opto-DAF-2 can impact IGF signaling in worms beyond DAF-2/DAF-16 signaling.

## Acknowledgements

We thank the laboratories of Dr. Alexander Mendenhall, Dr. Florence Solari, and Dr. Maxwell Heiman for their generous donations of worm strains and plasmids that greatly assisted this work. A.G. discloses support for the research of this work from NIH R35GM124883.

## Author Contributions

J.M. and A.G. conceived and designed the research strategy. E.G. assisted with worm microinjections, fluorescent imaging, and data analysis and quantification. C.T. assisted with cloning of multiple *daf-2* plasmids, fluorescent imaging, and data analysis and quantification. J.M. and A.G. analyzed the data and prepared the manuscript.

